# Application of Chloromethyl-Modified Lipophilic Dyes for Lipid Nanoparticle Tracking

**DOI:** 10.64898/2026.12.10.772391

**Authors:** Hannia V. Balcorta, Daniel Hernandez, Janine Hagar-Montoya, Jorge E. Triana, Rayce Korz, Sylvia L. Natividad-Diaz, Wilson Poon

## Abstract

Lipid nanoparticles (LNPs) are effective delivery vehicles in nanomedicine, particularly for nucleic acid-based treatments. Herein, we evaluated a fluorescent labeling method using chloromethyl-modified lipophilic dyes, namely CM-DiI and CM-DiD, which can be incorporated into LNPs during synthesis and contain thiol-reactive functional groups, for multimodal tracking of LNPs in vitro. To evaluate cargo delivery and functional protein synthesis, Cy5-labeled eGFP mRNA was utilized. Dynamic light scattering, the TNS assay, and XTT cell viability assays were employed to examine the physical and chemical characteristics, ionization behavior, and cellular responses to the tagged LNPs. In vitro studies using A549 cells and cardiomyocytes derived from induced pluripotent stem cells showed that CM-DiI and CM-DiD fluorescence remained detectable even after sample preparation procedures that involve delipidation, such as immunofluorescence and flow cytometry. These findings support the use of chloromethyl-modified lipophilic dyes as an easy, effective, and robust labeling approach for assessing LNP uptake, fluorescence retention, and functional delivery in vitro.

## INTRODUCTION

Lipid nanoparticles are one of the most promising methods to deliver drugs in modern nanomedicine, especially for nucleic acid-based treatments like mRNA and siRNA (1). Their therapeutic effectiveness, particularly in mRNA vaccines, has demonstrated that LNPs can protect delicate cargo and facilitate cellular uptake, while promoting functional protein expression in vivo (2,3). However, understanding their transport and distribution within cells and tissues after administration remains unclear due to the lack of methods for visualizing and tracking them at high resolution or over large tissue volumes (4,5)

Furthermore, the second constraint corresponds to what is being tracked. In multiple research studies, only the carrier, or the nanoparticle, is tagged, which fails to ensure the effective delivery of the payload or functional protein expression (6). Additional investigations label the cargo, such as fluorescently labeled mRNA, however this does not indicate the location of the nanoparticle carrier. In an ideal scenario, a full tracking strategy would let us observe all three elements simultaneously: (1) the LNP carrier, (2) the nucleic acid cargo that is inside it, and (3) the functional product that results from the nucleic acid delivery, which is the protein expression. Moreover, accomplishing all three at once can be technically challenging due to fluorophore stability difficulties, wavelength overlap, and chemical incompatibilities with nanoparticle formation and tissue processing (7–9).

Another limitation in fluorescence-based LNP tracking is the sample preparation procedures that are necessary for biological imaging. The most commonly used techniques involve either membrane permeabilization or lipid extraction, which may compromise the retention of lipid-associated fluorescent labels. For example, cultured cells used for immunocytochemistry or immunofluorescence are frequently treated with detergents, such as Triton X-100, to permeabilize cellular membranes and enable antibodies to access intracellular targets. These procedures may not necessarily result in complete delipidation, but they may interfere with lipid membranes and partially extract membrane associated components (10). Furthermore, standard histological processing and immunohistochemistry of tissue sections often employ organic solvents, such as ethanol, which may extract lipids during tissue preparation (5).

More intense delipidation is also employed in some three-dimensional imaging methods that use thick or intact tissues. These methods employ detergents or organic solvents to remove membrane lipids, reduce light scattering and improve penetration of imaging reagents, which enables the visualization of deeper structures within biological tissues (11–13). However, conventional lipophilic fluorescent dyes, whose retention is mainly dependent on their interaction with lipid structures, face a major challenge when lipid membranes are disrupted or removed. Therefore, fluorescent labeling strategies designed to be able to maintain detectable signals after membrane permeabilization or delipidation are of particular interest for tracking lipid-based nanocarriers while remaining compatible with subsequent biological staining and imaging procedures (5).

To address these limitations, we investigated chloromethyl-modified lipophilic dyes, including CM-DiI and CM-DiD, as a potential fluorescent labeling strategy for tracking LNP-associated signals following in vitro sample preparation techniques that involve delipidation. Chloromethyl lipophilic dyes are commonly used for membrane labeling due to its strong affinity for lipid structures, where its long hydrophobic alkyl chains allow it to remain embedded within lipid membranes (14). This feature makes them a strong marker for the location of lipid-based nanoparticles, unlike dyes that diffuse easily. In addition, CM-DiI and CM-DiD have a thiol-reactive chloromethyl (CM) group, allowing it to form covalent bonds with nearby biomolecules during sample processing (14). This property allows them to keep spatial information even after lipids are removed, thus preserving the location of lipid nanoparticles in the tissue. Moreover, the availability of dyes with different spectral properties provide us a greater flexibility when designing multichannel fluorescence imaging experiments involving additional fluorescent markers. Interestingly, to our knowledge, the use of CM-DiI and CM-DiD to fluorescently tag lipid-based nanoparticles and be used in multichannel imaging with tagged cargo and protein expression has not yet been explored.

When synthesizing lipid nanoparticles, CM-DiI can be added to the lipid solution (organic phase) to label the carrier. Moreover, in the aqueous solution we can add fluorescently tagged mRNA that can be used to track the delivery of cargo, along with a reporter protein expression to check if the functional delivery was effective (15,16). This combination makes it possible to track three different things at once: carrier uptake, cargo-associated fluorescence, and functional effect; thus, allowing us to observe how these three aspects are related in space and time in the same nanoparticle delivery system.

Here, we evaluated CM-DiI-labeled LNPs for fluorescence retention after in vitro sample preparation techniques that involve delipidation, multichannel detection of labeled mRNA and reporter expression, and compatibility with intracellular immunostaining. Additionally, CM-DiD-labeled LNPs were investigated to assess whether the fluorescence retention properties associated with chloromethyl modification could be extended to a spectrally distinct lipophilic dye. We characterized the formulations and tested them in A549 cells and human induced pluripotent stem cell-derived cardiomyocytes.

## RESULTS

To assess the utility of CM-DiI labeled LNPs in biological contexts, their physicochemical properties, ionization behavior, and cytocompatibility were evaluated. When synthesizing lipid nanoparticles, CM-DiI was added to the lipid solution to label the carrier. Additionally, fluorescently tagged mRNA with Cy5 was used to track the delivery of cargo, and reporter protein expression, like eGFP, was used to check if the functional delivery was effective (Figure 1). We also used the parent DiI dye that is non-chloromethylated as a control dye label of LNPs. Furthermore, CM-DiD was incorporated into a separate LNP formulation to investigate the applicability of chloromethyl-modified lipophilic dyes with different spectral properties for fluorescence retention following delipidation.

**Figure 1.**
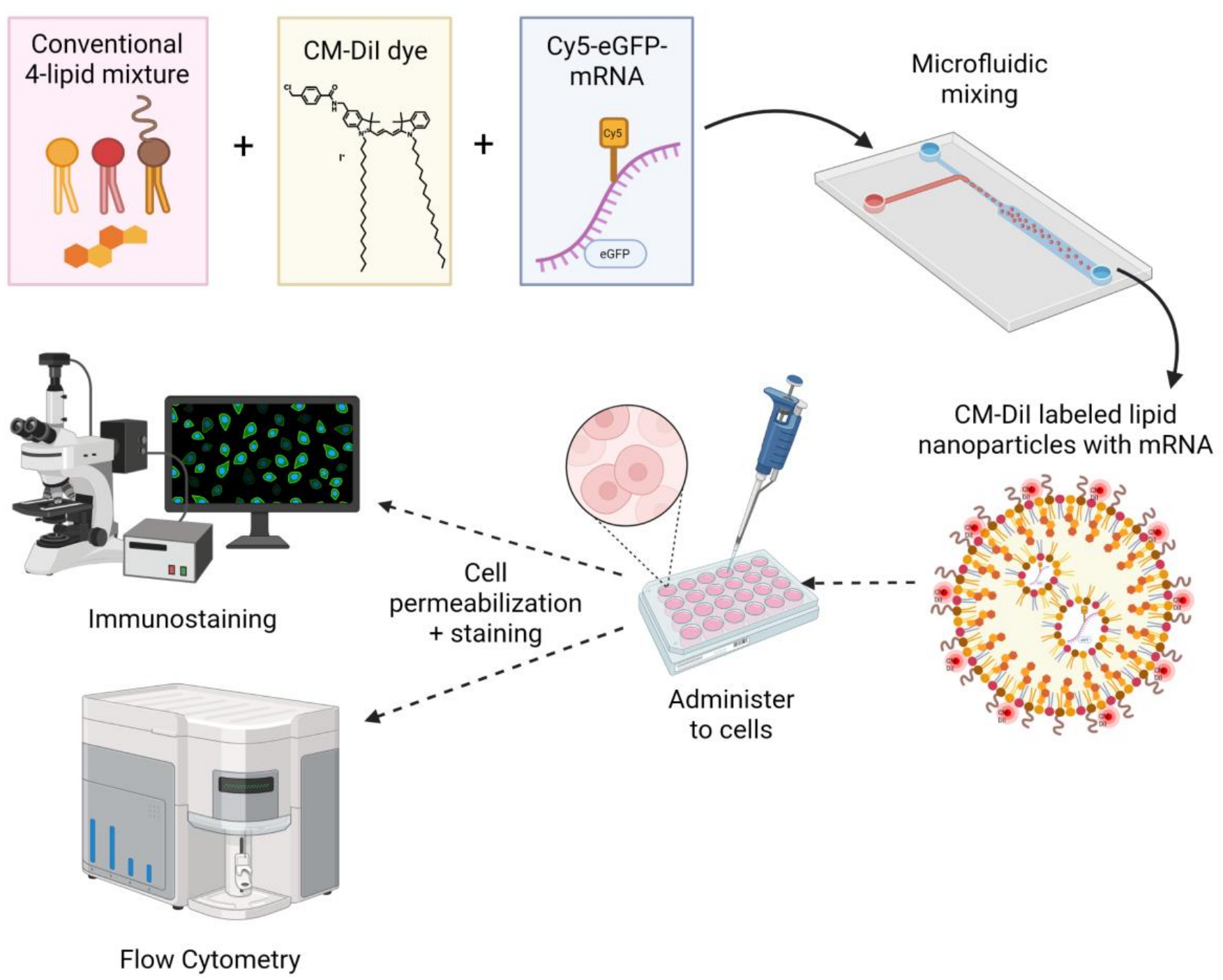
Schematic showing the strategy for developing and testing CM-DiI labeled, crosslinkable, fluorescent lipid nanoparticles. CM-DiI and Cy5-eGFP mRNA are incorporated during microfluidic formulation, followed by cellular administration, immunostaining, and flow cytometry. Created in BioRender. Balcorta, H. (2026) https://BioRender.com/x3alp9x

As shown in Figure 2A–C, the hydrodynamic size of the nanoparticles ranged from 112.2 to 171.6 nm. The hydrodynamic size of CM-DiI lipid nanoparticles containing 2.16 mol% of CM-DiI, as well as those loaded with Cy5-eGFP mRNA at a 0.55 mol% of CM-DiI, were approximately 140 nm. The polydispersity indices (PDI) of these samples ranged from 0.024 to 0.158, indicating that the samples were monodisperse (17). The surface charge of the LNP formulations were all nearly neutral or slightly negative. This charge profile is expected for LNP systems that are developed to transport nucleic acids (18). A surface that is almost neutral at physiological pH helps eliminate nonspecific interactions and makes the system more stable in biological environments. It also lets protons attach to the surface under endosomal conditions to help release the cargo (19, 20). Adding CM-DiI to the lipid bilayer did not significantly modify the overall surface charge. This demonstrates that this dye labeling approach maintains the nanoparticles’ chemical and physical properties as similar. We also confirmed the incorporation of CM-DiI and Cy5-labelled mRNA into the LNPs by UV-Vis spectrophotometry, as shown in the Supporting Information Figure S1.

**Figure 2.**
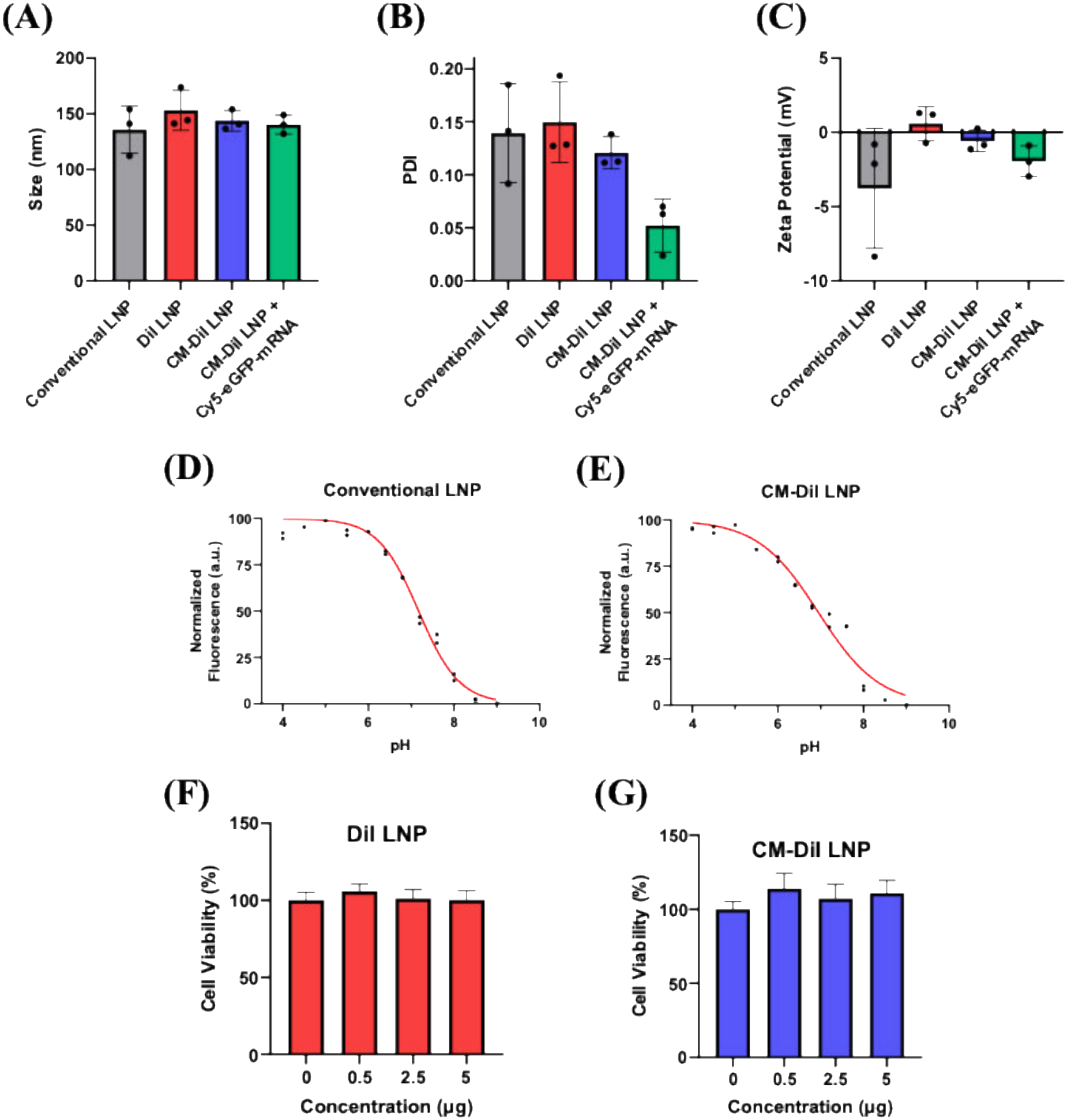
CM-DiI LNP characterization. (A–C) Hydrodynamic size, polydispersity index, and zeta potential; mean ± standard deviation, n = 3. (D–E) TNS assays for conventional LNPs and CM-DiI LNPs; n = 2. (F–G) XTT viability assays in A549 cells for DiI LNPs and CM-DiI LNPs; mean ± standard deviation, n = 6.

As shown in Figure 2D–E, the apparent pKa of the LNP formulations was determined using the TNS fluorescence assay. The apparent pKa values were 7.17 for conventional LNPs and 6.95 for CM-DiI LNPs, at a molar percentage of 2.16% CM-DiI. These apparent pKa values are in-line with other reported LNPs in literature and in clinical development.

Next, as shown in Figure 2F–G, the XTT assay was used to assess the effect of the LNPs on cell viability, which revealed minimal cytotoxicity across all treatment groups. Cells treated with DiI LNPs and CM-DiI LNPs (at a 2.16 mol% of DiI or CM-DiI, respectively) showed similar metabolic activity, indicating their cytocompatibility under the tested conditions. These findings collectively indicate the compatibility of CM-DiI labeling with the evaluated LNP formulations.

Flow cytometry and confocal microscopy were utilized to evaluate the uptake, intracellular retention, and functional delivery capabilities of LNPs within A549 cells and stem cell-derived cardiomyocytes. For confocal microscopy, prior to delipidation, A549 cells displayed considerable fluorescence following administration of DiI-, CM-DiI-, and CM-DiD-labeled LNPs, thus validating cellular uptake. However, subsequent to SDS-mediated delipidation, the retention of fluorescence differed among the evaluated lipophilic dyes. The DiI LNPs exhibited a marked decrease in fluorescence intensity, consistent with loss of the lipophilic label. In contrast, as demonstrated in Figure 3A, both CM-DiI- and CM-DiD-labeled LNPs maintained detectable fluorescence following SDS-mediated delipidation.

**Figure 3.**
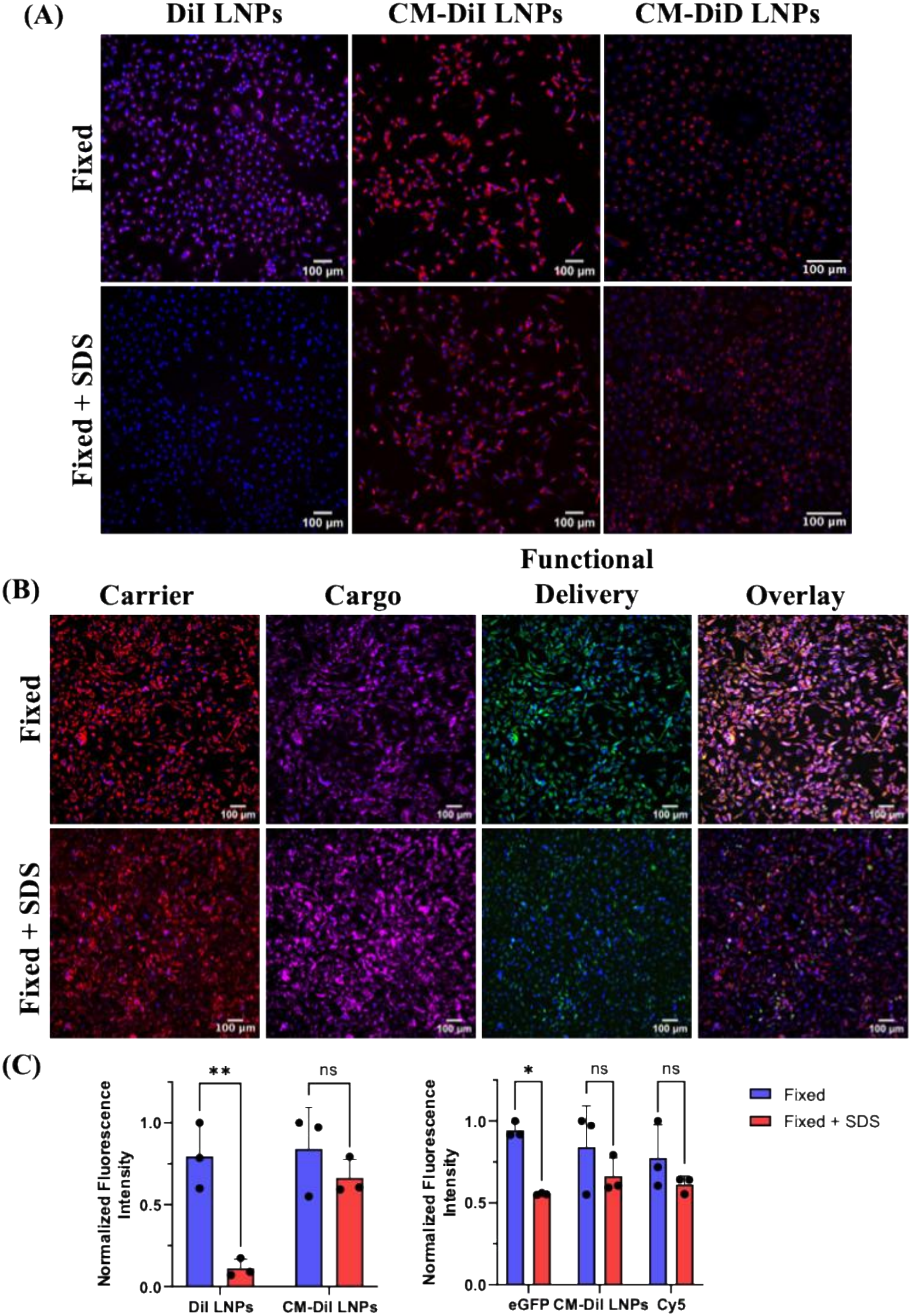
Fluorescence imaging of chloromethyl-modified lipophilic dye-labeled LNP retention and multichannel delivery readouts in A549 cells. (A) DiI LNPs, CM-DiI LNPs and CM-DiD LNPs before and after SDS-mediated delipidation. Blue represents nuclear staining and red represents the corresponding lipophilic dye. (B) CM-DiI LNPs encapsulating Cy5-eGFP mRNA before and after delipidation. Blue, red, purple, and green indicate nuclei, CM-DiI, Cy5-labeled cargo, and eGFP expression, respectively. (C) Normalized Fluorescence Intensity of DiI LNPs vs. CM-DiI LNPs, and CM-DiI LNPs encapsulating Cy5-eGFP-mRNA before and after delipidation; mean ± standard deviation, n = 3. DiI and CM-DiI were added at a concentration of 2.16 mol% each. CM-DiD was added at a concentration of 2.29 mol%.

The retention of CM-DiD fluorescence following lipid extraction further suggests that this labeling approach may not be limited to CM-DiI but could potentially be extended to other chloromethyl lipophilic dyes. These observations highlight the potential use of chloromethyl-based fluorescent labeling for tracking LNP-associated signals across different wavelengths.

As shown in Figure 3B, co-delivery experiments using CM-DiI LNPs encapsulating Cy5-eGFP mRNA, at a 2.16 mol% of CM-DiI, enabled simultaneous visualization of the carrier-associated label, its encapsulated payload, and the effectiveness of the functional delivery. The CM-DiI signal, detected within the red channel (Ex/Em: 556/571 nm), served as the carrier-associated readout; whereas the Cy5 signal, observed in the far-red channel (Ex/Em: 651/670 nm; pseudocolored purple in the figure), indicated the presence of the mRNA cargo. Furthermore, the presence of eGFP, as observed in the green channel (Ex/Em: 488/507 nm), corroborated successful functional delivery and mRNA translation inside cells. Overlay images showed the simultaneous detection of the three readouts. Encapsulation efficiency data are provided in Supporting Information Figure S2.

To examine fluorescence persistence over longer periods, fixed A549 cells treated with LNPs containing 0.06 or 0.55 mol% CM-DiI were imaged over six weeks during storage at 4 °C protected from light. Fluorescence remained visible in the PFA-only controls and Triton X-100-treated samples at week 6, whereas prolonged SDS exposure was associated with substantial signal loss (Supporting Information Figure S3). Notably, Triton X-100 is a non-ionic detergent, whereas SDS is a harsh anionic detergent. These observations indicate that the persistence of cell-associated CM-DiI fluorescence depends on the detergent and duration of exposure.

Furthermore, flow cytometry data provided an additional quantitative assessment of the fluorescence retention observed with CM-DiI-labeled LNPs and their comparison with conventional DiI-labeled LNPs. Measurements obtained across several channels (FL1 channel = 488 nm, FL3 channel = 555 nm, and FL6 channel = 647 nm) demonstrated that cells exposed to CM-DiI LNPs without cargo and CM-DiI LNPs with Cy5-eGFP-mRNA, at a 0.55 mol% of CM-DiI, exhibited notably elevated fluorescence intensity and positive population percentages following SDS treatment. Approximately 92% of cells treated with CM-DiI LNPs remained fluorescence-positive following delipidation, whereas cells treated with conventional DiI LNPs exhibited negligible fluorescence positivity. A one-way ANOVA with Tukey’s post hoc test, revealed highly significant differences between the PBS control and CM-DiI LNP-treated groups (p < 0.0001), whereas no significant difference was observed in fluorescence-positive populations between the PBS control and DiI LNP-treated groups following SDS treatment (p > 0.05). As shown in Figure 4A, the geometric mean fluorescence data supported the improved signal retention observed with CM-DiI compared to DiI, both at a concentration of 0.55 mol% of dye. Additionally, as demonstrated in Figure 4B–D, multi-channel analysis showed detection of the Cy5-labeled mRNA cargo and eGFP expression, with approximately 88%, 87%, and 97% of cells remaining positive for eGFP, CM-DiI, and Cy5, respectively, following SDS-mediated delipidation. Taken together, these results support that CM-DiI constitutes a reliable technique for assessing LNP uptake, retention, and functional delivery within an in vitro setting. In contrast, conventional DiI is less suitable for tracking LNPs in applications requiring delipidation, as its fluorescence signal is largely lost following lipid removal, limiting its ability to provide reliable carrier-associated information after sample processing.

**Figure 4.**
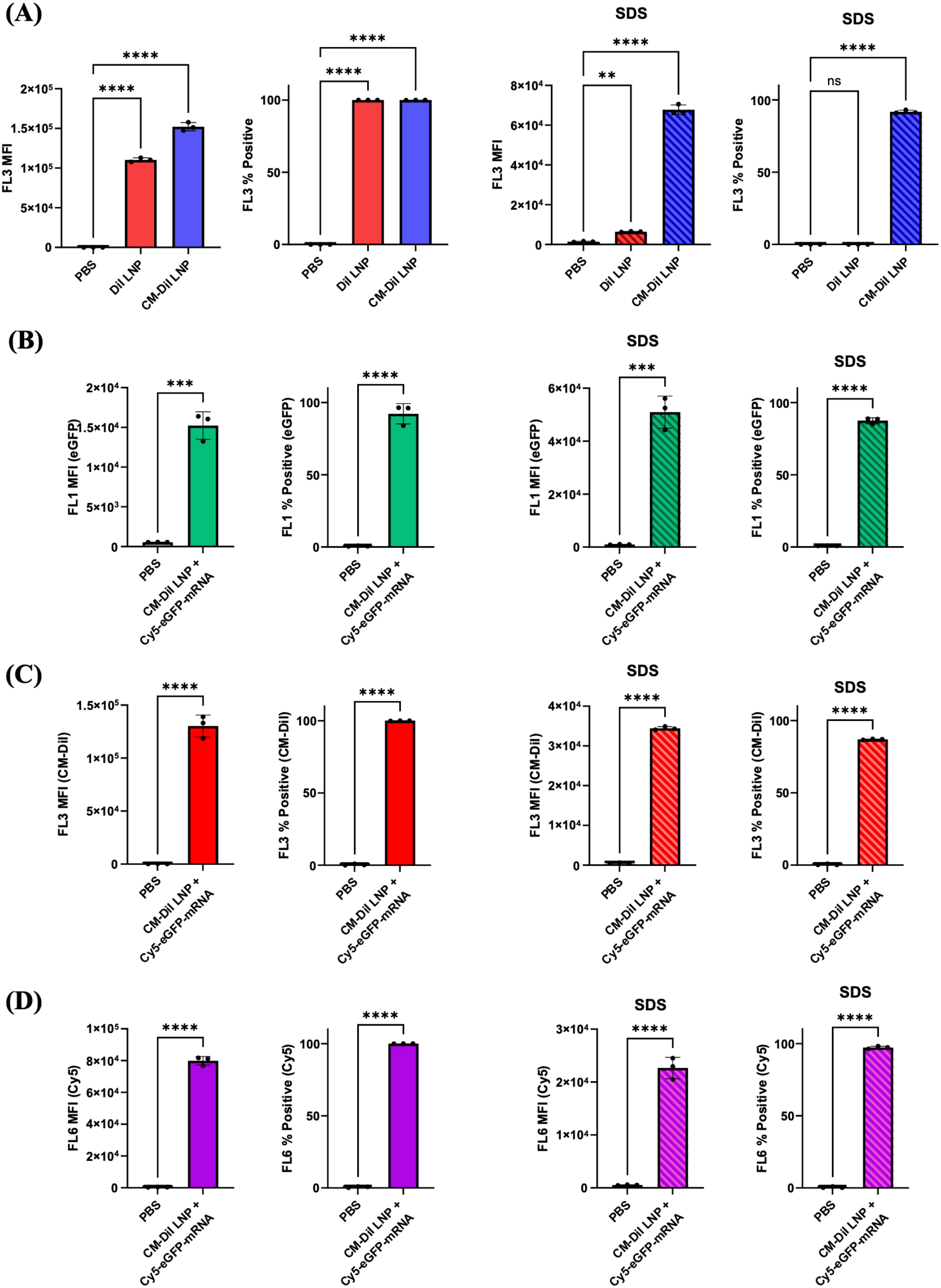
Flow cytometry analysis of (A) DiI LNPs compared to CM-DiI LNPs fluorescence and positive cell populations before and after lipid removal. Data are displayed as mean ± standard deviation with a sample size of n = 3. Statistical analysis performed by ordinary one-way ANOVA with normal (Gaussian) distribution method, where ns = not significant and **** = p < 0.0001. (B–D) eGFP expression, CM-DiI fluorescence, and Cy5 fluorescence before and after delipidation, respectively. Data are displayed as mean ± standard deviation with a sample size of n = 3. Statistical analysis performed by unpaired t test with normal (Gaussian) distribution method, where ns = not significant and **** = p < 0.0001.

Having demonstrated the retention of CM-DiI fluorescence following delipidation in A549 cells, we next investigated whether this labeling strategy could be applied to more specialized cell models that require intracellular immunostaining for phenotypic identification. Human induced pluripotent stem cell (hiPSC)-derived cardiomyocytes were selected to evaluate the compatibility of CM-DiI labeling with these sample preparation procedures (Figure 5). Three-dimensional fluorescence microscopy using z-stack acquisition was employed to visualize the spatial distribution of CM-DiI fluorescence and intracellular immunostaining throughout the sample. Cardiac troponin T (cTnT), a component of the cardiac sarcomeric contractile apparatus, is widely used as a standard marker for assessing cardiomyocyte differentiation (21). Unlike cell-surface markers, such as signal regulatory protein alpha (SIRPA), which can be detected without disrupting the plasma membrane, cTnT is an intracellular protein that requires membrane permeabilization to allow antibody access (22). However, these sample preparation procedures can disrupt lipid membranes and compromise the retention of conventional lipophilic dyes (5,10), making CM-DiI particularly relevant for this application. After SDS-mediated delipidation, CM-DiI fluorescence remained readily detectable. Immunostaining for cTnT, a cardiomyocyte-specific intracellular marker, confirmed successful differentiation and facilitated co-localization analysis. In contrast, conventional DiI exhibited substantial fluorescence loss following delipidation, limiting its use in combination with intracellular immunostaining. Its compatibility with intracellular antibody labeling and the continued presence of the CM-DiI signal after lipid removal support its application in tracking LNP-associated fluorescence while simultaneously identifying specific cellular phenotypes.

**Figure 5.**
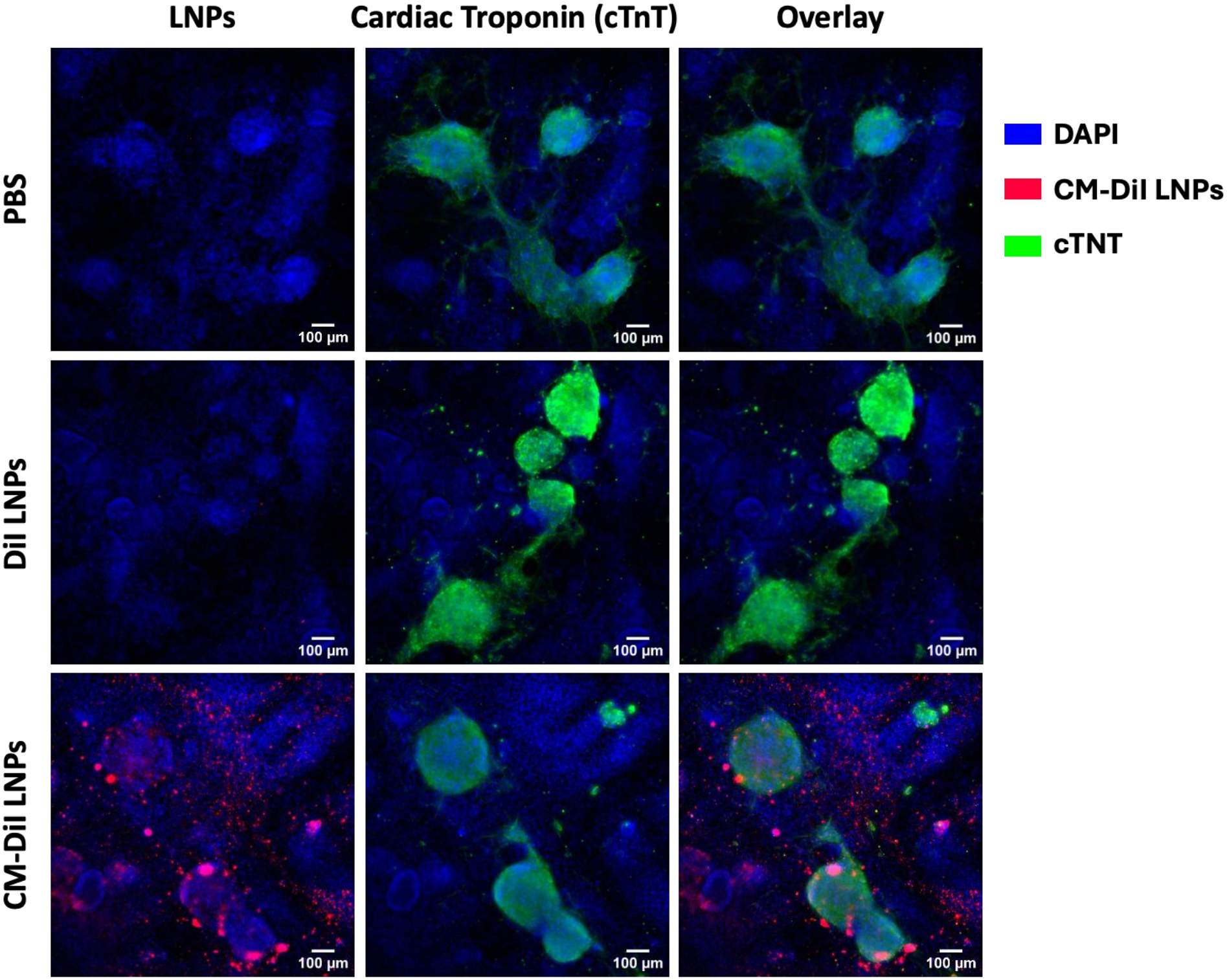
Immunostaining of stem cell-derived cardiomyocytes treated with CM-DiI LNPs versus DiI LNPs after delipidation. Images were acquired using 3D fluorescence microscopy through z-stack acquisition at successive focal planes. PBS-treated cells are included as a control. Blue indicates nuclei, red indicates the LNP-associated dye, and green indicates cardiac troponin T (cTnT). Columns show the dye channel, cTnT staining, and merged images.

The loss of the DiI signal is consistent with its dependence on lipid membrane association, a process that is disrupted by the removal of lipids. In contrast, CM-DiI and CM-DiD exhibited detectable fluorescence following delipidation in A549 cells, suggesting that the dyes maintained its association with cellular components even after the membrane integrity was compromised. This may be attributed to the chloromethyl functional group, which is expected to form covalent bonds with thiol-containing biomolecules in the cellular environment, thereby anchoring the dye within the cell (23).

The fluorescence retention observed with CM-DiD further supports the potential applicability of chloromethyl modification as a labeling strategy beyond a single lipophilic fluorophore. The availability of chloromethyl-modified dyes with distinct spectral properties could provide additional flexibility in the selection of fluorescent labels for LNP tracking, particularly when compatibility with other fluorescent reporters or immunostaining markers is required.

The fact that chloromethyl-modified dye-labeled LNP works with intracellular antibody staining is essential because it allows us to see both the retained label and the cell type in the same sample. The results highlight the advantages of chloromethylated dyes over traditional lipophilic dyes for labelling and tracking LNP-associated fluorescence in situations requiring both structural preservation and molecular selectivity.

## CONCLUSION

In conclusion, chloromethyl-modified lipophilic dyes represent a promising labeling strategy for tracking of LNP-associated fluorescence in situations where lipids may or need to be removed. In vitro studies using A549 cells and cardiomyocytes derived from induced pluripotent stem cells showed that CM-DiI fluorescence remained detectable after SDS-mediated delipidation and sample preparation. Additionally, the fluorescence retention observed with CM-DiD in A549 cells suggests that this strategy may be extended to other chloromethyl-modified lipophilic dyes with different spectral properties. We showed that chloromethyl-modified lipophilic dye labeling allows for the combination of localization and functional studies in a single experiment. Together, the characterization, fluorescence imaging, flow cytometry, and immunostaining results support CM-DiI and/or CM-DiD as a robust and versatile fluorescent labeling approach for assessing LNP uptake, retention, and functional delivery within in vitro settings.

## ASSOCIATED CONTENT

### Supporting Information

Detailed materials and experimental methods, including LNP formulation and physicochemical characterization, cell culture, fluorescence microscopy, flow cytometry, cardiomyocyte differentiation, immunostaining, and mRNA encapsulation efficiency. Additional supporting data include lipid formulation compositions (Tables S1 and S2), UV–vis absorption spectra (Figure S1), mRNA encapsulation efficiency and calibration curves (Figure S2), long-term CM-DiI fluorescence retention under detergent exposure (Figure S3), and representative flow cytometry plots before and after SDS-mediated delipidation (Figures S4 and S5).

## AUTHOR INFORMATION

### Corresponding Author

Wilson Poon – Department of Metallurgical, Materials, and Biomedical Engineering, University of Texas at El Paso, 500 W University Ave, El Paso, TX, USA 79968; Border Biomedical Research Center, University of Texas at El Paso, 500 W University Ave, El Paso, TX, USA 79968; ORCID: https://orcid.org/0000-0003-2192-3077;

### Author Contributions

The manuscript was written through contributions of all authors. All authors have given approval to the final version of the manuscript.

### Notes

The authors declare no competing financial interests.

### Funding Sources

W.P. acknowledges funding from the Lizanell and Colbert Coldwell Foundation NOAID20260167, the University of Texas System Trauma Research and Combat Casualty Care Collaborative (TRC4) awards 178667 and 175188, and the NIH-NCI Grant 1R21CA283583. S.N.D. and W.P. acknowledge funding support from NASA MPLAN MUREP Award Number NAID20230457, and CPRIT-TREC Project RP210153. S.N.D acknowledges funding from NIH SCORE SC2 Award Number 1SC2GM144164-01, and the Lizanell and Colbert Coldwell Foundation NOAID20260169. JHM acknowledges support from the GEM consortium fellowship.

## ACKNOWLEDGMENT

The authors acknowledge equipment use at the UTEP Border Biomedical Research Center (BBRC), which is generously supported in part by NIH-NIMHD Grant U54MD007592. The content is solely the responsibility of the authors and does not necessarily represent the official views of the NIH. Furthermore, some graphics were, in part, created with BioRender.com.

## ABBREVIATIONS

LNP: lipid nanoparticle
CM-DiI: chloromethyl-modified DiI
CM-DiD: chloromethyl-modified DiD
DLS: dynamic light scattering
PDI: polydispersity index
TNS: 2-(p-toluidino)-6-naphthalene sulfonic acid
SDS: sodium dodecyl sulfate
PFA: paraformaldehyde
PBS: phosphate-buffered saline
eGFP: enhanced green fluorescent protein
cTnT: cardiac troponin T
hiPSC: human induced pluripotent stem cell
EE: encapsulation efficiency
3D: three-dimensional

## Notes

### Competing Interest Statement

The authors have declared no competing interest.

## REFERENCES

1. Akinc A, Maier MA, Manoharan M, Fitzgerald K, Jayaraman M, Barros S, et al. The Onpattro story and the clinical translation of nanomedicines containing nucleic acid-based drugs. Nat Nanotechnol. 2019 Dec;14(12):1084–7. doi:10.1038/s41565-019-0591-y

2. Balcorta HV, Contreras Guerrero VG, Bisht D, Poon W. Nucleic Acid Delivery Nanotechnologies for In Vivo Cell Programming. ACS Appl Bio Mater. 2024 Aug 19;7(8):5020–36. doi:10.1021/acsabm.3c00886

3. Hou X, Zaks T, Langer R, Dong Y. Lipid nanoparticles for mRNA delivery. Nat Rev Mater. 2021 Dec;6(12):1078–94. doi:10.1038/s41578-021-00358-0

4. Sindhwani S, Syed AM, Wilhelm S, Glancy DR, Chen YY, Dobosz M, et al. Three-Dimensional Optical Mapping of Nanoparticle Distribution in Intact Tissues. ACS Nano. 2016 May 24;10(5):5468–78. doi:10.1021/acsnano.6b01879

5. Balcorta HV, Mata Corral MY, Gallegos A, Chavez J, Perez J, Balivada S, et al. Development of Chemical Tags for Universal Lipid Nanoparticle Visualization and Tracking in 2D and 3D Imaging. Nano Lett. 2025 May 14;25(19):7682–9. doi:10.1021/acs.nanolett.5c00311

6. Allen TM, Cullis PR. Liposomal drug delivery systems: From concept to clinical applications. Adv Drug Deliv Rev. 2013 Jan 1; Advanced Drug Delivery: Perspectives and Prospects 65(1):36–48. doi:10.1016/j.addr.2012.09.037

7. Dean KM, Palmer AE. Advances in fluorescence labeling strategies for dynamic cellular imaging. Nat Chem Biol. 2014 Jul;10(7):512–23. doi:10.1038/nchembio.1556

8. Chung K, Wallace J, Kim SY, Kalyanasundaram S, Andalman AS, Davidson TJ, et al. Structural and molecular interrogation of intact biological systems. Nature. 2013 May;497(7449):332–7. doi:10.1038/nature12107

9. Cullis PR, Hope MJ. Lipid Nanoparticle Systems for Enabling Gene Therapies. Mol Ther. 2017 Jul 5;25(7):1467–75. doi:10.1016/j.ymthe.2017.03.013

10. Miller KK, Wang P, Grillet N. High-resolution immunofluorescence imaging of mouse cochlear hair bundles. STAR Protoc. 2022 Jun 17;3(2):101431. doi:10.1016/j.xpro.2022.101431

11. Gilleron J, Querbes W, Zeigerer A, Borodovsky A, Marsico G, Schubert U, et al. Image-based analysis of lipid nanoparticle–mediated siRNA delivery, intracellular trafficking and endosomal escape. Nat Biotechnol. 2013 Jul;31(7):638–46. doi:10.1038/nbt.2612

12. Chen F, Tillberg PW, Boyden ES. Optical imaging. Expansion microscopy. Science. 2015 Jan 30;347(6221):543–8. doi:10.1126/science.1260088 PubMed PMID: 25592419; PubMed Central PMCID: PMC4312537.

13. Yau CN, Lai HM, Lee K, Kwok AJ, Huang J, Ko H. Principles of deep immunohistochemistry for 3D histology. Cell Rep Methods. 2023 Apr 20;3(5):100458. doi:10.1016/j.crmeth.2023.100458 PubMed PMID: 37323568; PubMed Central PMCID: PMC10261851.

14. Andrade W, Seabrook TJ, Johnston MG, Hay JB. The use of the lipophilic fluorochrome CM-DiI for tracking the migration of lymphocytes. J Immunol Methods. 1996 Aug 14;194(2):181–9. doi:10.1016/0022-1759(96)00083-X

15. Sahin U, Karikó K, Türeci Ö. mRNA-based therapeutics — developing a new class of drugs. Nat Rev Drug Discov. 2014 Oct;13(10):759–80. doi:10.1038/nrd4278

16. Karikó K, Muramatsu H, Welsh FA, Ludwig J, Kato H, Akira S, et al. Incorporation of Pseudouridine Into mRNA Yields Superior Nonimmunogenic Vector With Increased Translational Capacity and Biological Stability. Mol Ther. 2008 Nov 1;16(11):1833–40. doi:10.1038/mt.2008.200

17. Danaei M, Dehghankhold M, Ataei S, Hasanzadeh Davarani F, Javanmard R, Dokhani A, et al. Impact of Particle Size and Polydispersity Index on the Clinical Applications of Lipidic Nanocarrier Systems. Pharmaceutics. 2018 Jun;10(2):57. doi:10.3390/pharmaceutics10020057

18. Yang L, Gong L, Wang P, Zhao X, Zhao F, Zhang Z, et al. Recent Advances in Lipid Nanoparticles for Delivery of mRNA. Pharmaceutics. 2022 Dec;14(12):2682. doi:10.3390/pharmaceutics14122682

19. Semple SC, Akinc A, Chen J, Sandhu AP, Mui BL, Cho CK, et al. Rational design of cationic lipids for siRNA delivery. Nat Biotechnol. 2010 Feb;28(2):172–6. doi:10.1038/nbt.1602

20. Heyes J, Palmer L, Bremner K, MacLachlan I. Cationic lipid saturation influences intracellular delivery of encapsulated nucleic acids. J Controlled Release. 2005 Oct 3;107(2):276–87. doi:10.1016/j.jconrel.2005.06.014

21. Burridge PW, Matsa E, Shukla P, Lin ZC, Churko JM, Ebert AD, et al. Chemically defined generation of human cardiomyocytes. Nat Methods. 2014 Aug;11(8):855–60. doi:10.1038/nmeth.2999

22. Dubois NC, Craft AM, Sharma P, Elliott DA, Stanley EG, Elefanty AG, et al. SIRPA is a specific cell-surface marker for isolating cardiomyocytes derived from human pluripotent stem cells. Nat Biotechnol. 2011 Nov;29(11):1011–8. doi:10.1038/nbt.2005

23. Lumiprobe. Lumiprobe [Internet]. [cited 2026 Oct 28]. CM-DiI, lipophilic tracer. Available from: https://www.lumiprobe.com/p/celltracker-cm-di-i-tracer

