## Supporting Information for "Application of Chloromethyl-Modified Lipophilic Dyes for Lipid Nanoparticle Tracking"

*To whom correspondence should be addressed: wpoon@utep.edu

### MATERIALS AND METHODS

#### 1. Materials

The LNP-102 Exploration Kit (catalog number 35425), DiI (catalog number 30423), and LipidLaunch LNP Apparent pKa Assay Kit (TNS Method; catalog number 702680) were purchased from Cayman Chemical. CM-DiI was obtained from Lumiprobe (catalog number 180854-97-1), CM-DiD was obtained from VWR Avantor (catalog number AATB22059), and ARCA Cy5 EGFP mRNA (5-moUTP; catalog number R1009) was obtained from APExBIO. Fetal bovine serum (FBS; catalog number 35-010-CV), penicillin–streptomycin (catalog number 30-001-CI), and phosphate-buffered saline (PBS; catalog number 21-040-CM) were obtained from Corning. Dulbecco’s modified Eagle medium (DMEM) with 4.5 g/L glucose, L-glutamine, and sodium pyruvate (catalog number MT10013CV) was used for A549 culture.

Citrate buffer (0.5 M, pH 4.0; J61249AK), 4% paraformaldehyde (PFA) in PBS (catalog number J61899.AP), and NucBlue Fixed Cell ReadyProbes Reagent (DAPI; catalog number R37606) were obtained from Thermo Scientific. EasySep buffer (catalog number 20144) was obtained from STEMCELL Technologies. Anhydrous ethanol (catalog number 615101000) and 10% sodium dodecyl sulfate (SDS) stock solution (catalog number BP2436-1) were obtained from Fisher Scientific. The XTT Cell Viability Assay Kit (catalog number 30007) was obtained from Biotium, and the QuantiFluor RNA System (catalog number E3310) was obtained from Promega.

#### 2. Microfluidic preparation and washing of LNPs

Lipids were dissolved in ethanol and mixed with the aqueous citrate-buffer phase using a NanoGenerator Flex-S microfluidic mixer (Precigenome) at a total flow rate of 3 mL/min and an aqueous-to-lipid flow-rate ratio of 3:1. The aqueous phase for empty LNPs contained 30 µL of 0.5 M citrate buffer (pH 4.0) and 270 µL of Nanopure water, yielding 50 mM citrate buffer. For mRNA-loaded LNPs, 284 µL of diluted citrate buffer was mixed with 16 µL of Cy5-eGFP mRNA solution, targeting an N/P ratio of 10:1.

After formation, LNPs were diluted with PBS to a final ethanol concentration of 5% (v/v), washed three times with PBS using Amicon Ultra 30 kDa molecular-weight-cutoff filter units at a velocity of 7500 × g for 15 minutes each wash, and reconcentrated into 100 µL of PBS per batch. LNPs were stored at 4 °C for no longer than one month.

#### 3. Lipid composition and CM-DiI/CM-DiD loading

The conventional dye-free lipid composition was SM-102/DSPC/cholesterol/DMG-PEG(2000) at 50/10/38.5/1.5 mol%. Stock concentrations were 100, 25, 10, and 1.25 mg/mL, respectively. CM-DiI, CM-DiD and DiI stocks were prepared at 2.5 mg/mL. The lipid quantities were held constant while the CM-DiI/CM-DiD/DiI volume was varied. CM-DiI/DiI content is reported throughout as 0.06, 0.55, or 2.16 mol%, calculated relative to the sum of the four lipid components along with the incorporated dye. CM-DiD content is reported throughout as 2.29 mol%.

| Component | 0.06 mol% CM-DiI | 0.55 mol% CM-DiI | 2.16 mol% CM-DiI | 2.29 mol% CM-DiD |
| --- | --- | --- | --- | --- |
| **DSPC** | 10.20 | 10.15 | 9.99 | 9.97 |
| **Cholesterol** | 38.57 | 38.37 | 37.75 | 37.70 |
| **DMG-PEG(2000)** | 1.52 | 1.51 | 1.49 | 1.48 |
| **SM-102** | 49.66 | 49.41 | 48.62 | 48.55 |
| **CM-dye** | 0.06 | 0.55 | 2.16 | 2.29 |

**Table S1.** Formulation composition of chloromethyl-modified lipophilic dye-labeled LNPs by mol%. Each formulation used 3.2 µL DSPC, 14.8 µL cholesterol, 30.24 µL DMG-PEG(2000), and 3.5 µL SM-102 stock. CM-DiI stock volumes were 0.25, 2.5, and 10 µL, respectively. The CM-DiI molecular weight used in the calculations was 1142.96 g/mol. CM-DiD stock volume was 10 µL and the molecular weight used in the calculations was 1077.55 g/mol.

| Component | 0.07 mol% DiI | 0.67 mol% DiI | 2.63 mol% DiI |
| --- | --- | --- | --- |
| **DSPC** | 10.20 | 10.14 | 9.94 |
| **Cholesterol** | 38.56 | 38.33 | 37.57 |
| **DMG-PEG(2000)** | 1.52 | 1.51 | 1.48 |
| **SM-102** | 49.65 | 49.35 | 48.38 |
| **DiI** | 0.07 | 0.67 | 2.63 |

**Table S2.** Formulation composition of DiI LNPs by mol%. Each formulation used 3.2 µL DSPC, 14.8 µL cholesterol, 30.24 µL DMG-PEG(2000), and 3.5 µL SM-102 stock. DiI stock volumes were 0.25, 2.5, and 10 µL, respectively. The DiI molecular weight used in the calculations was 933.9 g/mol.

#### 4. Physicochemical characterization

Hydrodynamic diameter (Z-average), polydispersity index (PDI), and zeta potential were measured using a Zetasizer Pro (Malvern Panalytical). Samples were prepared by adding 10 µL of LNP suspension to 990 µL of Nanopure water (1:100 dilution). Three independently prepared LNP batches were analyzed for each formulation ($n = 3$). Absorbance spectra were measured using a Shimadzu UV-1900i UV–vis spectrophotometer.

#### 5. TNS and XTT assays

Apparent pKa was determined using the LipidLaunch TNS assay. Each of the 12 buffer solutions was diluted by mixing 100 µL buffer with 900 µL water. Probe solution was prepared by mixing 8.3 µL TNS probe with 992 µL water. Each well contained 90 µL diluted buffer, 5 µL LNP suspension (approximately 500 µM, diluted in PBS), and 5 µL diluted probe. The plate was gently shaken for 20 minutes at room temperature protected from light. Fluorescence was measured using a BioTek Synergy H1 plate reader at 320 nm excitation and 450 nm emission. The fluorescence at pH 9.0 was subtracted from that at each other pH for the corresponding sample. A four-parameter regression in

GraphPad Prism 9 was used to determine the pH at 50% maximal fluorescence. Two independently prepared LNP batches were analyzed (n = 2).

For XTT assays, A549 cells were seeded into 96-well plates at 10,000 cells per well and incubated for 24 h at 37 °C and 5% $CO_2$ before treatment. LNP formulations were administered at the lipid doses indicated in the corresponding figure. Activated XTT solution was prepared by mixing 25 µL activation reagent with 5 mL XTT solution; 25 µL activated solution was added to 100 µL culture medium per well. Cells were incubated for 24 h at 37 °C and 5% $CO_2$ protected from light. Absorbance was measured at 475 nm using a BioTek Synergy H1, with the 690 nm reading subtracted as background. Viability was expressed relative to untreated controls. Six independently prepared LNP batches were analyzed (n = 6).

#### 6. A549 culture, dosing, fixation, and lipid removal for microscopy

A549 cells, an immortalized human lung carcinoma cell line, were cultured in DMEM supplemented with 10% FBS and 1% penicillin–streptomycin at 37 °C and 5% $CO_2$. For confocal microscopy, cells were plated in 24-well plates at $0.05 \times 10^6$ cells/mL in 1 mL per well (50,000 cells per well) and allowed to attach overnight. Cells receiving CM-DiI LNPs encapsulating Cy5-eGFP mRNA were treated with 250 ng/µL and incubated for 48 h before fixation to permit eGFP expression. For DiI, CM-DiI LNPs, and CM-DiD LNPs without mRNA, dosing was normalized using an optical density of 0.319 measured with the UV–vis spectrophotometer.

Cells were fixed with 4% PFA for 1 hour at room temperature. After removal of fixative and washing with PBS, samples assigned to lipid removal were incubated with 4% SDS for 2 hours at room temperature. Samples were then washed and kept in PBS for imaging. NucBlue Fixed Cell reagent was used for nuclear staining.

#### 7. Fluorescence microscopy and image analysis

Fluorescence images were acquired using a Leica DMi8 THUNDER Imager Live Cell and 3D Assay fluorescence microscope with a 10× objective. Acquisition settings were held constant between comparison groups. Separate channels were used to visualize the CM-DiI label, Cy5-labeled mRNA, eGFP expression, and the nuclear stain. Fluorescence retention was quantified with FIJI 2.16.0 software as shown in Figure 3C of the main manuscript ($n = 3$).

#### 8. Long-term fluorescence imaging under detergent exposure.

A549 cells were incubated for 24 hours with LNPs containing 0.06 or 0.55 mol% CM-DiI, with the administered LNP preparations normalized to an optical density of 0.319. Following fixation with 4% paraformaldehyde (PFA), cells were maintained in PBS alone or PBS containing sodium dodecyl sulfate (SDS; 1%, 2%, or 4%) or Triton X-100 (TX; 0.1% or 0.5%). Samples were stored at 4 °C protected from light for six weeks. Detergent-treated samples remained in their respective detergent solutions throughout the storage period. Fluorescence images were acquired from the same wells at weeks 0, 2, 4, and 6 (See Figure S3). Exposure, illumination, detector gain, and image display settings were maintained consistently across time points and CM-DiI formulations.

#### 9. Flow cytometry

A549 cells were seeded into 6-well plates (9.6 $cm^2$ per well) at a density of 10,000 cells per well, allowed to attach for one day, and treated with LNPs for 48 h. DiI LNPs and CM-DiI LNPs without mRNA were dosed using an optical density of 0.319 with dose scaling based on well surface area. Cy5-eGFP-mRNA-loaded CM-DiI LNPs were administered at 1500 ng mRNA total per well.

Cells were washed once with PBS and detached using 500 µL of 1X Trypsin per well for 5 min, followed by addition of 1 mL EasySep buffer. Cell suspensions were collected and centrifuged at 300 × g for 5 minutes. Supernatant was removed and pellets were resuspended in 4% PFA for 30 minutes.

After centrifugation and removal of PFA, samples assigned to lipid removal received 1 mL of 4% SDS for 1 hour at room temperature. These samples were centrifuged, washed once with PBS, and centrifuged again. Pellets were resuspended in 500 µL EasySep buffer and transferred to 5 mL polystyrene round-bottom tubes with cell-strainer caps. Samples were stored protected from light at 4 °C for no longer than one week before acquisition on a Beckman Coulter Gallios flow cytometer.

Fixed-only samples were not treated with SDS. The supplied plots include forward-scatter versus side-scatter cell selection and forward-scatter integral versus height singlet selection. eGFP, CM-DiI, and Cy5 fluorescence were displayed in the GFP/FL1, FL3, and FL6 channels, respectively. Representative fixed-only gating plots are provided in Figure S4.Flow cytometry was performed using a Gallios flow cytometer (Beckman Coulter). eGFP and CM-DiI fluorescence were excited using the 488 nm laser and detected through 525/50 nm (FL1) and 620/30 nm (FL3) bandpass filters, respectively. Cy5 fluorescence was excited using the 638 nm red and detected through a 660/20 nm bandpass filter (FL6). Forward-scatter (FS) and side-scatter (SS) detector voltages were maintained at 220 and 160 V, respectively. For fixed-only samples, FL1, FL3, and FL6 detector voltages were 375, 313, and 379 V, respectively. For fixed + delipidated samples, the corresponding voltages were 480, 440, and 455 V.

Single-color controls were used to determine fluorescence compensation. An FL1-to-FL3 compensation coefficient of 42.49% was applied to both fixed-only and fixed plus SDS samples. A total of 10,000 events were acquired per sample. The gating hierarchy comprised all events, cells, singlets, and subsequent fluorescence analysis. Cells were gated using forward- and side-scatter signals, and singlets were identified using forward-scatter integral versus height. PBS-treated controls were included for each processing condition. Fluorescence positivity thresholds were applied consistently within each processing condition, with separate threshold sets for fixed-only and fixed plus SDS samples.

Data were analyzed using Kaluza Analysis 2.3 (Beckman Coulter; version 2.3.00001.20296) and gating thresholds were set based on the corresponding PBS controls to determine background fluorescence.

Initially, debris was excluded by gating a side scatter intensity (SS INT) vs forward scatter intensity (FS INT) plot to select the main cell population based on size, provided in Figure S4 and S5. Fluorescence gates were then set for the positive population for each channel based on the single-color and negative controls including CM-DiI (carrier), Cy5 (cargo) and eGFP (functional expression). Compensation was applied as necessary to correct for spectral overlap between channels. Final populations were measured as a percentage of cells positive for each marker to determine nanoparticle uptake, cargo delivery and functional expression (See Figure S4 and S5).

#### 10. Cardiomyocyte differentiation, LNP treatment, and immunostaining

Human induced pluripotent stem cells (hiPSCs; catalog number GM25267) were differentiated into cardiomyocytes through sequential modulation of Wnt/β-catenin signaling using a protocol optimized at the 3D Microphysiological Systems Laboratory (3DMPSL) (1). The cells were plated at a density of 140,000 cells per well in a 12-well plate coated with hESC-qualified Matrigel (Corning, Cat. No. 08774552). After plating, were maintained in culture for three days until they reached approximately 70% confluency. On day 0, cells received CHIR99021 in RPMI 1640 medium (Gibco, catalog number 11875093) supplemented with B-27 Minus Insulin (Thermo Scientific, catalog number A1895601) to induce mesoderm differentiation. On day 3, the medium was replaced with RPMI 1640 containing B-27 Minus Insulin and IWP-4 to inhibit Wnt signaling and promote cardiac specification. On day 5, cells received RPMI 1640 supplemented with B-27 Minus Insulin without IWP-4. On day 7, the medium was replaced with RPMI 1640 containing B-27 Supplement with insulin (Thermo Scientific, catalog number 17504044). Beating cardiomyocytes appeared between days 8 and 15, and the medium was replaced every two days. Cells were used for LNP experiments on day 15. Cardiomyocytes were identified by cardiac troponin T (cTnT) immunostaining.

Before administration, CM-DiI-labeled and DiI-labeled LNPs were incubated with Human Serum supplied by the Poon Laboratory to promote protein-corona formation (Sigma-Aldrich, catalog number H4522). Differentiated cultures were treated with the corresponding LNP formulations at a 0.06 mol% and dosed at a 0.319 optical density for 24 hours before fixation.

Following treatment, culture medium was removed, and samples were washed with PBS (Corning, catalog number 21-040-CV). Cells were fixed with 4% paraformaldehyde (Thermo Scientific, catalog number J19943-K2) for 30 minutes at room temperature and washed twice with PBS. Samples were permeabilized with 0.4% (v/v) Triton X-100 in PBS for 10 minutes and washed twice with PBS. Samples were subsequently treated with 4%SDS for 50 minutes, followed by five PBS washes. Nonspecific antibody binding was blocked with 2% (w/v) bovine serum albumin (BSA) in PBS for 10 minutes at room temperature.

Samples were incubated overnight at 4 °C with a mouse monoclonal anti-cTnT antibody (clone 13-11; Invitrogen, catalog number MA5-12960) diluted in BSA blocking solution at a concentration of 2.5 mg/mL. After three PBS washes, samples were incubated with goat anti-mouse IgG (H+L) conjugated to Alexa Fluor 647 (Invitrogen, catalog number A32728) diluted in BSA blocking solution at a concentration of 2.5 mg/mL for 2 hours at room temperature protected from light. Samples were washed three times with PBS.

Nuclei were stained with NucBlue Fixed Cell ReadyProbes Reagent (DAPI; Invitrogen, catalog number R37606) for 10 minutes at room temperature, followed by a PBS wash. F-actin was subsequently stained with ActinGreen 488 ReadyProbes Reagent (Invitrogen, catalog number R37110) for 10 minutes at room temperature, followed by another PBS wash. Samples were maintained submerged in PBS and imaged by 3D fluorescence microscopy. When imaging was not performed immediately, samples were stored in PBS at 4 °C protected from light.

#### 11. mRNA encapsulation efficiency

mRNA encapsulation efficiency was assessed using the QuantiFluor RNA System. Free RNA and total RNA were quantified against the corresponding TE and TX calibration curves, respectively. Three replicate measurements were collected per sample condition. Background-corrected fluorescence was converted to RNA amounts using the corresponding calibration equation. Encapsulation efficiency was calculated as: EE (%) = 100 × (total RNA − free RNA) / total RNA.

Fluorescence was measured with a Synergy H1 plate reader at 492 nm excitation and 540 nm emission. Calibration curves are included in Figure S2. The calibration fit used the six standards spanning 0 ng/μL to 125 ng/μL. Using the displayed calibration equations, free and total RNA were 6.9746 and 116.9511 ng/μL, respectively, giving 94% encapsulation efficiency from the condition means.

All assay components were equilibrated to room temperature before use. Working 1X TE buffer was prepared by diluting the supplied 20X TE buffer 20-fold with nuclease-free water. The TX working solution was prepared by mixing 100 µL of Triton X-100 (Thermo Scientific, catalog number 327371000) with 9900 µL of 1X TE buffer, yielding 1% (v/v) Triton X-100. QuantiFluor RNA dye was diluted 1:400 in 1X TE buffer and mixed thoroughly.

For free-RNA measurements, 1 µL of LNP suspension was mixed with 29 µL of 1X TE buffer per well. For total-RNA measurements, 1 µL of LNP suspension was mixed with 29 µL of TX working solution per well. Each condition was prepared in triplicate and incubated at 70 °C for 12 minutes protected from light. Each sample well received 200 µL of QuantiFluor RNA dye working solution, resulting in a final assay volume of 230 µL. The plate was mixed thoroughly and incubated for 5 minutes at room temperature protected from light. Fluorescence was measured using a BioTek Synergy H1 plate reader at excitation and emission wavelengths of 492 and 540 nm, respectively.

Free and total RNA amounts were determined using the corresponding TE and TX calibration curves. Encapsulation efficiency was calculated as $100 \times$ (total RNA − free RNA)/total RNA.

#### SUPPLEMENTARY FIGURES

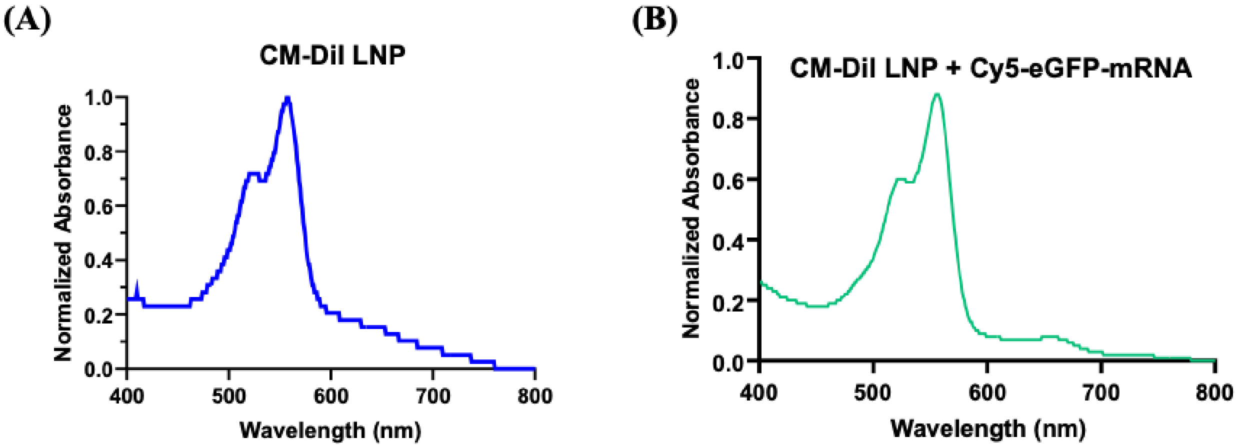


**Figure S1.** Supplied UV–vis spectra of (A) CM-DiI LNPs and (B) CM-DiI LNPs containing Cy5-eGFP mRNA over 400 to 800 nm.

| Sample | ng/well | Concentration (ng/μL) | EE % |
| --- | --- | --- | --- |
| **CM-DiI LNPs + Cy5-eGFP-mRNA + TE** | 6.9746 | 109.9765 | 94% |
| **CM-DiI LNPs + Cy5-eGFP-mRNA + TX** | 116.9511 | | |

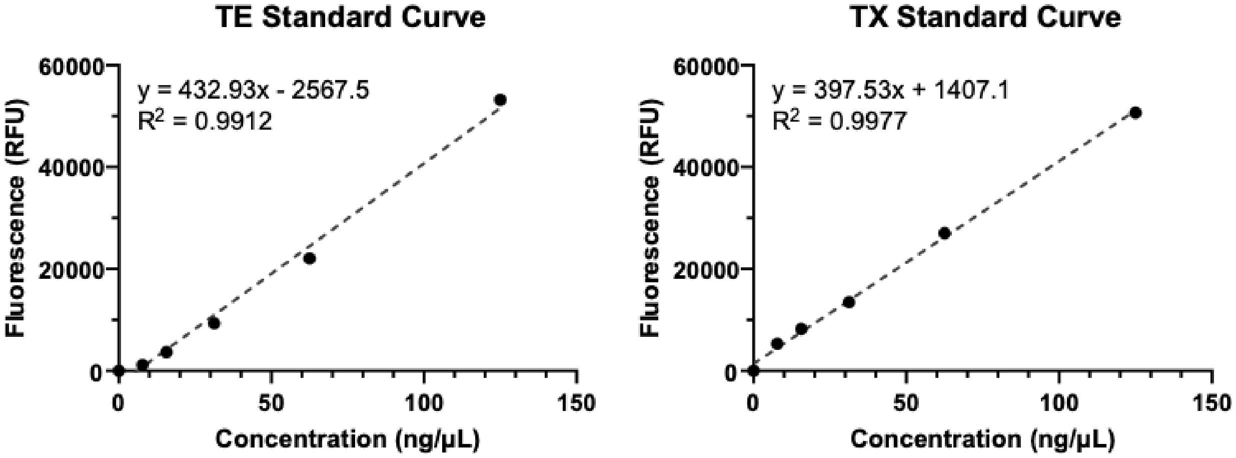


**Figure S2.** Encapsulation Efficiency of CM-DiI LNPs with Cy5-eGFP-mRNA. RNA calibration curves reconstructed from the six background-corrected standards used in the supplied TE and TX graphs. TE: $y = 432.93x - 2567.5$, $R^2 = 0.9912$; TX: $y = 397.53x + 1407.1$, $R^2 = 0.9977$. The calculated encapsulation efficiency of the CM-DiI LNPs with Cy5-eGFP-mRNA used was 94%, based on mean fluorescence from three replicate measurements per condition.

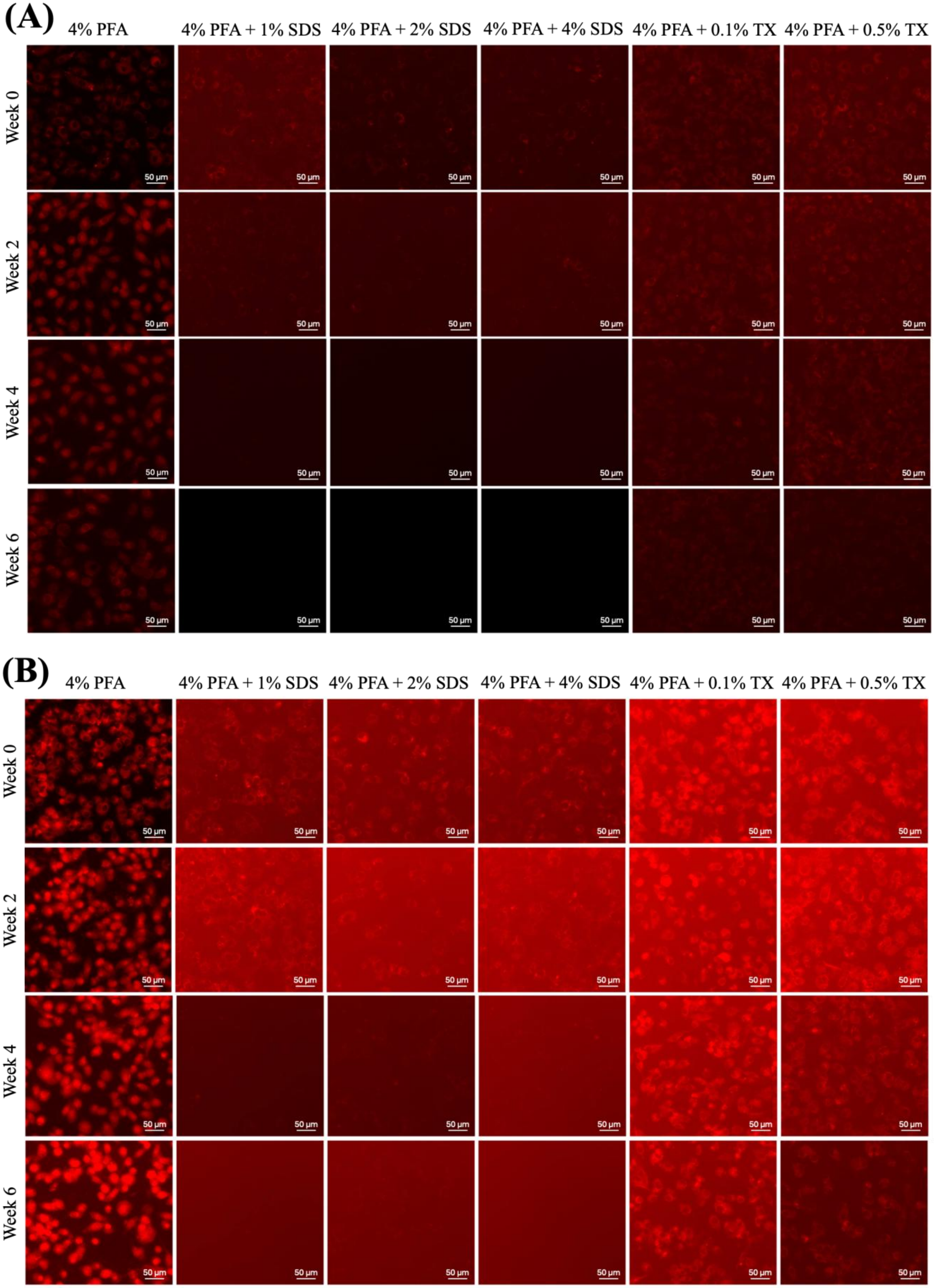

(A)
4% PFA
4% PFA + 1% SDS
4% PFA + 2% SDS
4% PFA + 4% SDS
4% PFA + 0.1% TX
4% PFA + 0.5% TX
Week 0
Week 2
Week 4
Week 6
50 μm
(B)
4% PFA
4% PFA + 1% SDS
4% PFA + 2% SDS
4% PFA + 4% SDS
4% PFA + 0.1% TX
4% PFA + 0.5% TX
Week 0
Week 2
Week 4
Week 6
50 μm

**Figure S3.** CM-DiI fluorescence in fixed A549 cells during six weeks of storage with or without detergent. A549 cells were incubated for 24 hours with LNPs containing (A) 0.06 mol% or (B) 0.55 mol% CM-DiI, using LNP preparations normalized to an optical density of 0.319. Following fixation with 4% PFA, cells were stored in PBS alone or solutions containing 1%, 2%, or 4% SDS or 0.1% or 0.5% Triton X-100 (TX) at 4 °C protected from light. Detergent exposure continued throughout the six-week storage period. The same wells were imaged at weeks 0, 2, 4, and 6 using consistent acquisition and display settings. Red fluorescence corresponds to CM-DiI. Scale bars: 50 μm.

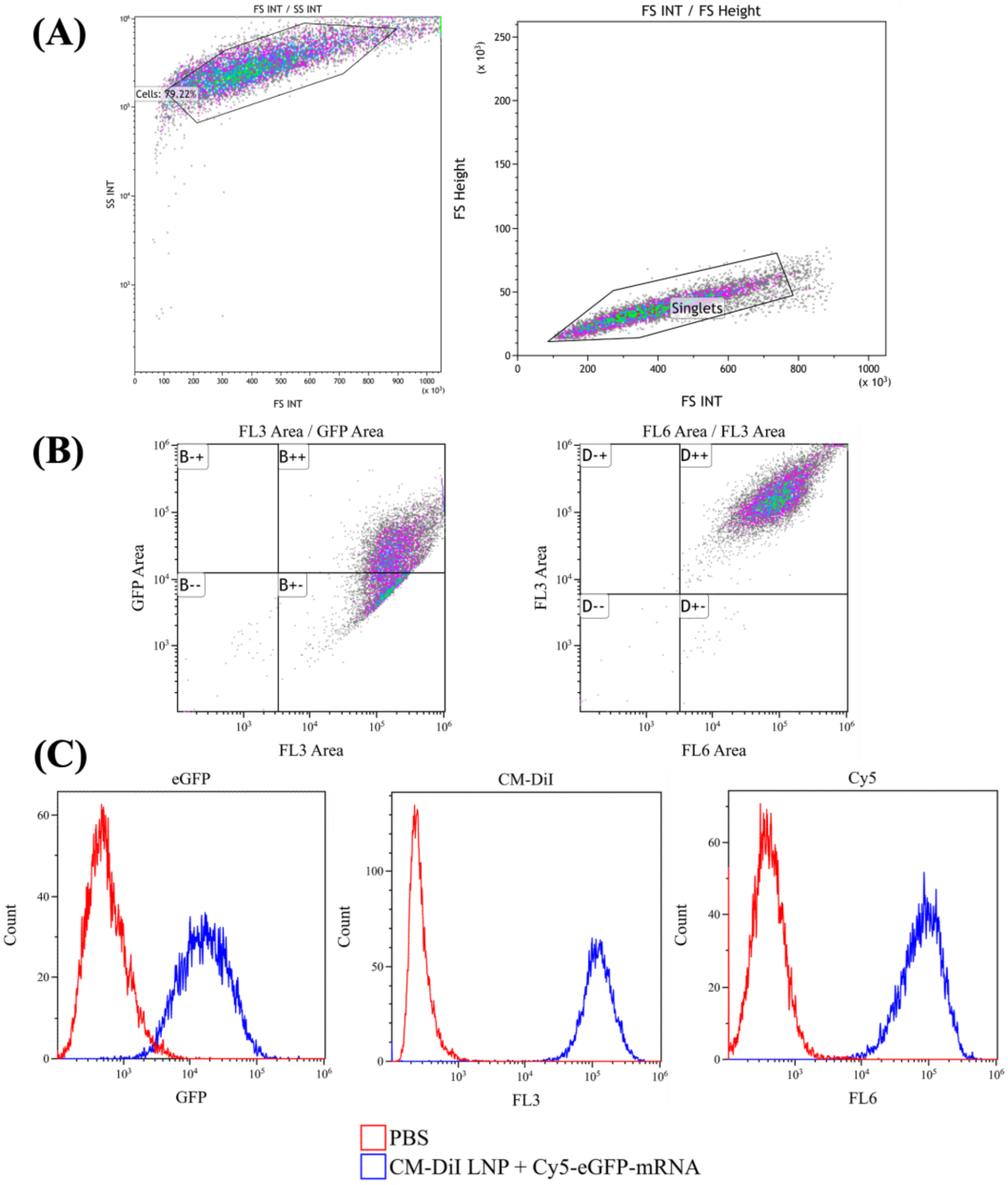


**Figure S4.** Representative plots supplied for fixed, non-delipidated A549 samples. (A) Forward-scatter integral versus side-scatter integral cell gate, the displayed gate contains 79.22% of its parent events, and forward-scatter integral versus height singlet gate. (B) CM-DiI (FL3) Area versus eGFP (FL1) Area fluorescence, and Cy5 (FL6) Area versus CM-DiI (FL3) Area fluorescence. (C) Representative fluorescence histograms for fixed-only A549 samples. Red, PBS controls; blue, CM-DiI LNPs containing Cy5-eGFP mRNA. The supplied histograms show treatment-associated fluorescence above PBS controls in the eGFP, CM-DiI, and Cy5 channels before SDS treatment. Counts and axis ranges are reproduced as supplied.

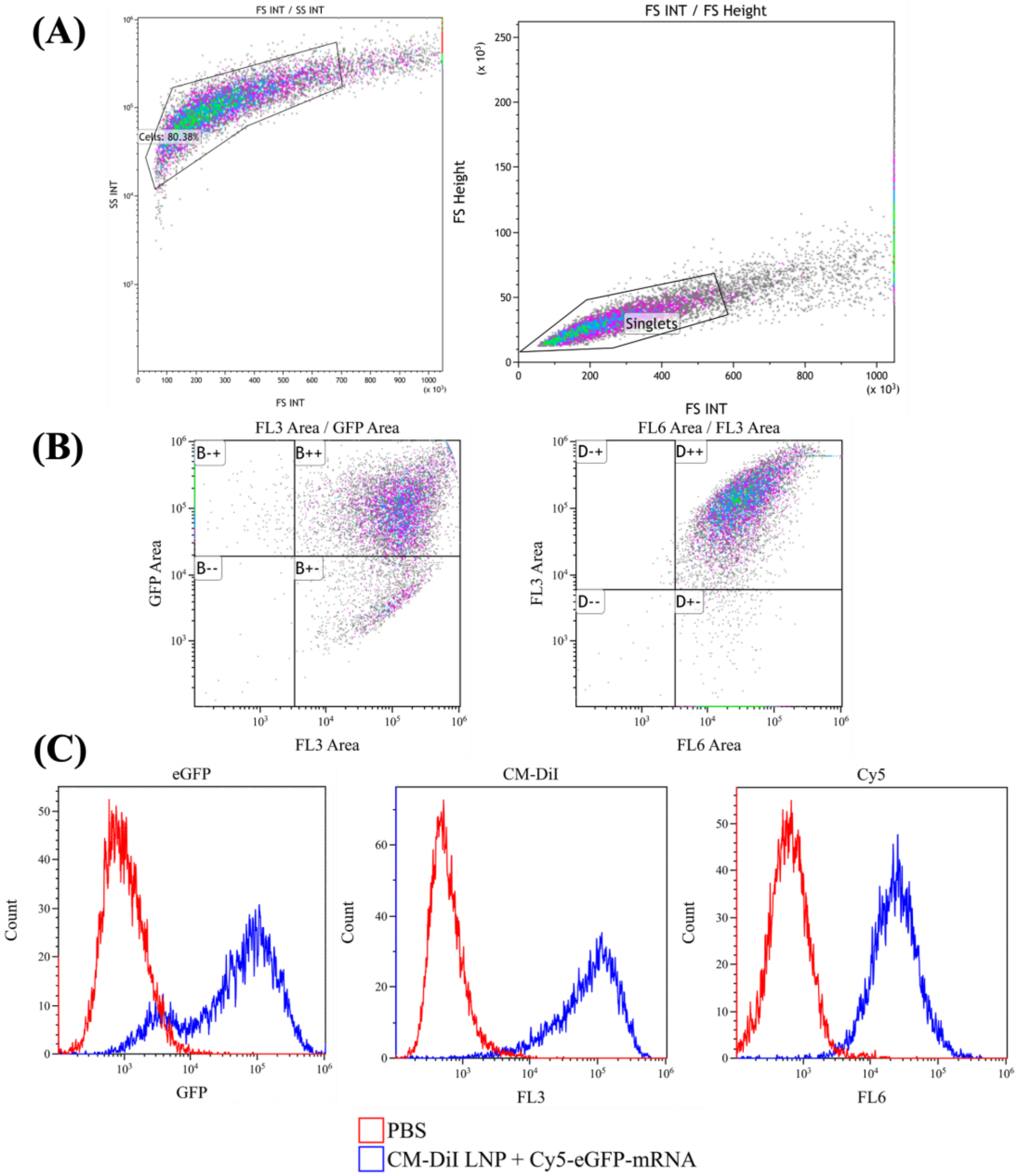


**Figure S5.** Representative A549 flow-cytometry plots after fixation and treatment with 4% SDS for 1 hour at room temperature. (A) Forward-scatter versus side-scatter cell gate, containing 80.38% of its parent events, and singlet selection using forward-scatter integral versus height. (B) CM-DiI (FL3) Area versus eGFP (FL1) Area, and Cy5 (FL6) Area versus CM-DiI (FL3) Area. (C) Representative fluorescence histograms for SDS-treated A549 samples. Red, PBS controls; blue, CM-DiI LNPs containing Cy5-eGFP mRNA. The supplied histograms show treatment-associated fluorescence above PBS controls in the eGFP, CM-DiI, and Cy5 channels after SDS treatment. Counts and axis ranges are reproduced as supplied.

#### Supplementary References:


1. Stark BL, Perez JL, Borrego EA, Poon W, Natividad-Diaz SL. 3D Printable and Electrically Conductive Hyaluronic Acid Hydrogel for Cardiac and Vascular Tissue Engineering Applications. ACS Omega. 2026 Sep 1;11(34):50769–77. doi:10.1021/acsomega.6c00607
